# How humans learn the energetic costs of new environments to guide walking decisions

**DOI:** 10.64898/2026.11.30.770310

**Authors:** Vinicius da Eira Silva, Jessica C. Selinger, J. Maxwell Donelan, Daniel S. Marigold

## Abstract

People predict the consequences of walking across complex terrain, pre-emptively adapting their gait to different surface characteristics. Such predictions require learning relationships between external cues, often visual, and internal energetic consequences. Although people can learn to predict the energetic consequences of new gaits, little is known about how we learn to predict energetic consequences of new environments. Here, we tested if, and how, people learn to predict the cost of new terrains and use these predictions to guide path choice. Participants learned the least costly of three paths composed of coloured step-targets. They wore an exoskeleton that altered leg resistance based on step-target colour, changing the cost of each step. We measured the paths participants chose with their feet, the information they gathered with their eyes, and the strategies they reported with their words. All participants identified the optimal path but adopted different learning strategies. Some learned each path’s total cost based on its location. Others learned individual step costs based on step-target colour, allowing them to identify the optimal path faster and generalize more broadly in new environments. These participants continued to visually explore after converging on the optimal path, whereas those relying on path location explored less. Our models closely matched experimental results, suggesting that the brain uses reinforcement learning to optimize path choices. Overall, people can learn to predict the energetic consequences of new environments, and how they associate contextual cues with internal costs—at individual-step or entire-path levels—shapes their gaze and walking behaviours.

## INTRODUCTION

People proactively adjust their gait to compensate for the predicted consequences of traversing different terrains. This is evident when walking up or down a slope [1,2], over or around an obstacle [3–5], across a known slippery [6,7] or compliant surface [8], and even when stepping onto a moving walkway [9]. One obvious reason for a change in gait is to ensure stability, though it may also represent a strategy of energy optimality [4,10–13]. For example, people minimize the mechanical energy cost of transport to cross holes of varying depths and lengths in the ground [11]. Furthermore, when people face uneven terrain, they modulate push-off forces and walking speed up to eight steps ahead of each terrain feature to minimize energy expenditure [12]. Predicting these costs (or other consequences) requires learning a relationship between external contextual cues in the environment, often through visual information, and the resulting internal energetic consequences in the body. Although there is evidence to suggest that people can learn to predict the energetic consequences of new gaits [14–18], little is known about how we learn to predict the energetic consequences of new environments.

Exploration in a new environment allows for the discovery of the optimal movement or sequence of movements. Exploring different actions and learning to exploit the option that yields the greatest reward forms the basis of reinforcement learning [19,20]. Evidence suggests that reinforcement learning theory can explain how people acquire and optimize new walking strategies [18,21,22] and that energetic cost may serve as an internal reward signal [15,17,18]. In most of these paradigms people had to internally sense energetic cost based on a self-generated gait parameter. The nervous system may receive short latency estimates of energy use necessary for learning new gaits from blood gas chemoreceptors, group III/IV metabosensitive muscle afferents, and/or proprioceptors signaling muscle force and length [13]. However, to learn the energetic cost consequences of a new environment, a person must associate the internally generated cost with external contextual cues related to a terrain characteristic. To form this association, the brain must assign credit to the source of the cost [23,24], considering both the timing and location of the sensed changes in cost. Visual information likely plays a key role in forming this association during exploration.

People actively shift their gaze to visually sample the environment and gather contextual cues. This visual exploration with the eyes helps reduce uncertainty about terrains ahead [25–28]. It also facilitates the decision of where to place the feet and the identification of a preferred walking path [27,29–34]. These roles imply that people have learned how the characteristics of the environment impact their actions and use vision to identify appropriate contextual cues. For example, seeing snowy or icy surfaces ahead versus a path with abundant dry patches leads to different walking strategies or route choices. When walking in familiar environments, the distribution of gaze differs depending on the terrain [27,33–38], and people may tune how far ahead of each step they direct gaze based on terrain complexity such that it facilitates an energetically optimal gait [27]. However, it remains unclear how visual exploration evolves as people learn the cost consequences of walking in new environments.

Here, we determined if, and how, people learn to predict the cost of new terrains and use these predictions to guide path choices. To address these questions, participants had to learn the least costly of three possible walking paths. The paths consisted of different coloured step-targets, and the participants wore an exoskeleton that altered leg resistance based on the chosen step-target colour, altering the cost of each step. During the experiment, we measured the path choices that participants made, where they directed gaze as they deliberated, and what they reported about how they learned. We also developed reinforcement learning models to test whether distinct learning strategies could explain participants’ walking behaviour. We tested three competing hypotheses related to path choice: (1) people learn the cost of individual step choices, making path choices based on the summed cost of individual steps; (2) people learn the cost of whole paths and use this information to choose a path, or (3) people are unable to optimize based on cost when deciding on a path. We also tested the hypothesis that the strategies people use to make path decisions are reflected in their gaze patterns.

## RESULTS

Participants (n = 24; 4 later excluded as detailed in Methods section) performed a visually guided walking task in which they wore exoskeletons on both legs and had to walk across one of three paths projected on the ground. Each path in the projected environment consisted of four 40 x 44 cm step-targets, with each step-target being one of three colours (blue, yellow, or orange). Each path had a unique configuration of coloured targets that did not change (**Fig.1**). One can think of each colour as a different type of terrain. As participants stepped on a target, we changed the exoskeleton’s resistive torque according to the colour via an experimenter pressing a button, which affected the cost of the subsequent step [17]. Thus, each walking path had a different cost consequence associated with it. We did not inform participants of the colour-dependent resistive torque penalties (or colour-cost consequences); instead, we told them that the exoskeleton would occasionally resist their movements, and their task was to find the most cost-efficient (least effortful) path to walk across. They were also informed that they could not change paths midway through walking. Each trial began with a fixation cross positioned in the centre of where the paths would appear. After the environment image appeared, participants had one second to visually explore the paths from a stationary position before an auditory cue signaled them to begin walking. Participants could take up to two steps before reaching the paths. To test for learning, participants completed 25 trials with one environment (i.e., learning trials). To test for the ability to transfer learning, we altered the environment so that each path consisted of step-targets of a single colour. Participants then completed five walking trials in this new environment (i.e., transfer trials). During the experiment, we recorded path choices and gaze data. To capture gaze behaviour during the deliberation stage of the decision-making process, we analyzed participants’ gaze data from the appearance of the environment until step initiation. After the experiment, we asked participants about their learning strategies.

**Figure 1.**
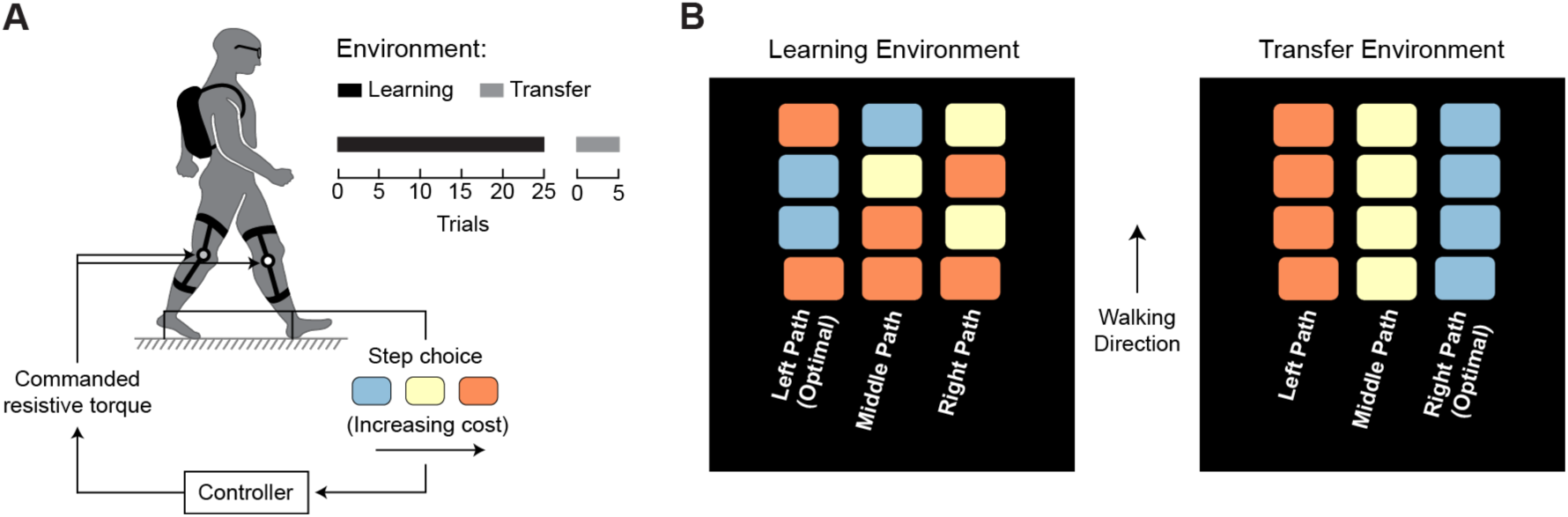
Illustration of equipment, protocol, and environments. **A:** During walking trials, participants wore an exoskeleton on each leg, which increased the resistive torque at the knee joint based on their step choice. A backpack housed the control and power electronics. A mobile eye tracker recorded gaze. On each of 25 learning trials and 5 transfer trials, participants had to choose one of three paths to walk across. **B:** The learning and transfer environments used in the human experiments and modelling are shown, with the optimal (least costly) paths differing between environments.

### *People who learn the cost of a step learn the optimal path faster than those who learn the cost* of an entire path

People differed in the strategy and speed in which they learned the optimal path. Although all participants learned the optimal path, our post-experiment questioning revealed an interesting distinction. Some participants (11 of 20) reported learning the colour-step-cost relationship, consistent with our first hypothesis. We refer to these participants as the step learner group. Other participants (9 of 20) reported learning the cost of each entire path and remained unaware of the specific colour-step-cost relationship, consistent with our second hypothesis. We refer to these participants as the path learner group. The two learning groups differed in their rate of learning the optimal path. Specifically, the step learner group demonstrated faster learning of the optimal path than the path learner group (**Fig. 2A**; Group x Trial interaction: estimate ± SE = 0.085 ± 0.032, p = 0.0078; Odds ratio = 1.09, 95% CI = 1.023 -1.159). Overall, these results demonstrate that both groups successfully integrated energetic costs into their decision-making algorithm to learn the optimal path, with the step learner group demonstrating faster learning.

**Figure 2.**
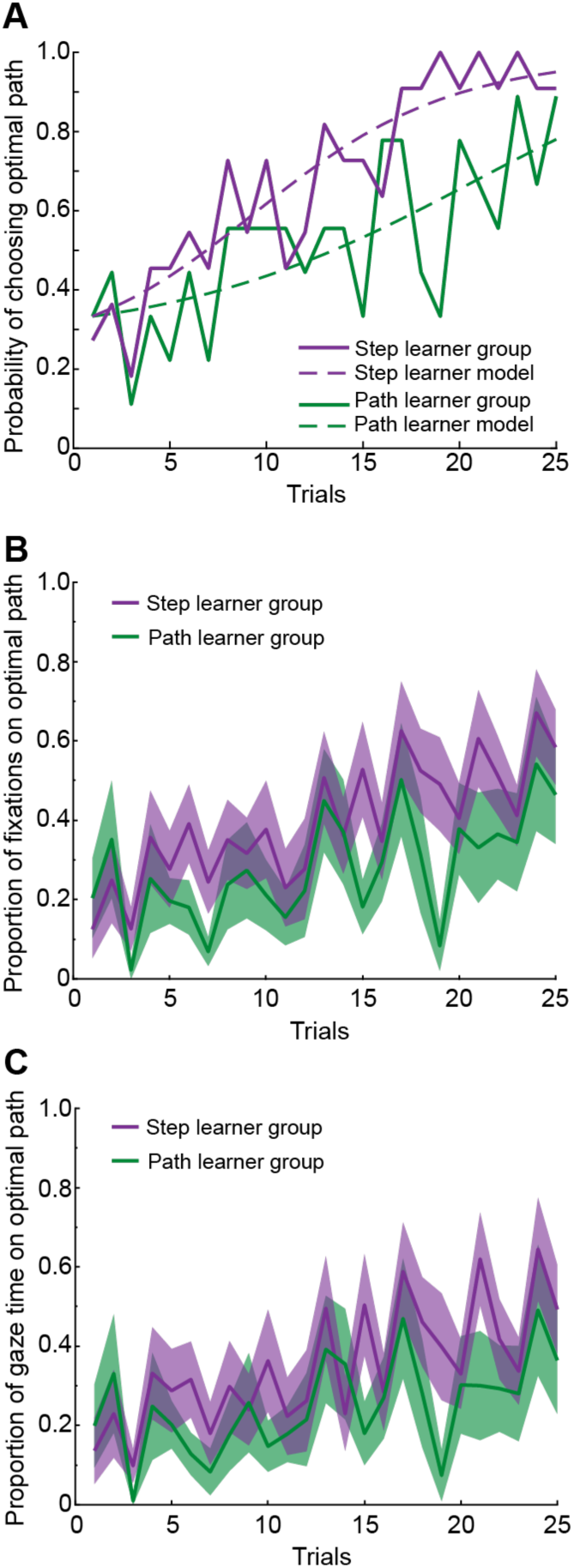
How choosing to look at and walk across the optimal path changes across trials in the learning environment. **A**: Participant data and model fits for the probability of choosing the optimal path. Individual participant path choices of both groups are illustrated in Fig. S1. **B:** Proportion of fixations on the optimal path across learning trials during the deliberation stage (group mean ± SE). **C:** Proportion of gaze time on the optimal path across learning trials during the deliberation stage (group mean ± SE). Gaze metrics after the deliberation stage are shown in Fig. S2.

Simple reinforcement learning models well described our human path choice results. Based on our hypothesis that learners may learn the cost of individual steps or whole paths, we developed two models. Both models used the same fixed parameters fitted from our data and shared cost-update and path-choice rules, differing only in which contextual cue the learning agent used (see Methods). The step learner model stores step-target costs based on their colour and estimates the cost of each path by summing the step-target costs. The path learner model stores one estimated cost for each path. As in our human experiment, the step learner model learned the optimal path faster than the path learner model (**Fig. 2A**).

To determine if gaze behaviour mirrored walking choices, we plotted the proportion of fixations (**Fig. 2B**) and gaze time (**Fig. 2C**) directed to the optimal path during the deliberation stage (i.e., before step initiation to start walking). For each group, both the number of fixations and gaze time on the optimal path increased across trials, in accordance with their path choices. Regardless of whether participants chose to walk along the optimal path, the proportion of gaze directed to this path never exceeded, on average, approximately 60%. This suggests that gaze behaviour serves as an information-seeking tool rather than gaze merely reflecting path choice.

### Gaze durations on certain targets or paths did not reflect the strategies that learners used

We hypothesized that the groups would preferentially direct gaze to areas of the environment based on the contextual cues they used to learn the optimal walking path. Here, contextual cues were colour, representing different step terrain, or path location. For example, step learners—who learn the relationship between colour and step cost—may preferentially direct gaze to certain colours, perhaps biased to the low-cost blue target or the high-cost orange target, independent of path placement. However, for both groups, gaze predominantly concentrated on the central region of the environment across each path, which contained each of the different colours (**Fig. 3A**). To define gaze-analysis windows, we used the first of three consecutive optimal-path choices as an operational reference trial, which we refer to as the convergence trial (see **Fig. S1** for individual participant path choices across trials). This rule does not imply that learning ended or that participants subsequently chose the optimal path exclusively. Groups did not differ in their proportion of gaze time directed at one coloured step-target pre- or post-converging on the optimal path (**Fig. 3B**; non-significant main effect of Group and all interactions with Group, p > 0.05). Regardless of group, participants spent significantly more time looking at the orange targets compared to the blue targets (main effect of colour: F_2,102_ = 5.07, p = 0.0079, *η*_p_^2^ = 0.09), but there were twice as many orange targets in the learning environment. In addition, groups did not differ in their proportion of gaze time directed to any of the paths pre- or post-converging on the optimal path (**Fig. 3C**; non-significant main effect of Group and all interactions with Group, p > 0.05). However, regardless of group, participants spent the most time looking at the middle path, followed by the optimal path, and then the right path (main effect of Path: F_2,102_ = 44.83, p = 1.07e-14, *η*_p_^2^ = 0.47). Furthermore, participants spent more time looking at the optimal path post-converging on this path compared to pre-convergence trials (Time x Path interaction: F_2,102_ = 9.42, p = 1.76e-4, *η*_p_^2^ = 0.16). Taken together, step learners and path learners did not differ in how they directed gaze based on contextual cues.

**Figure 3.**
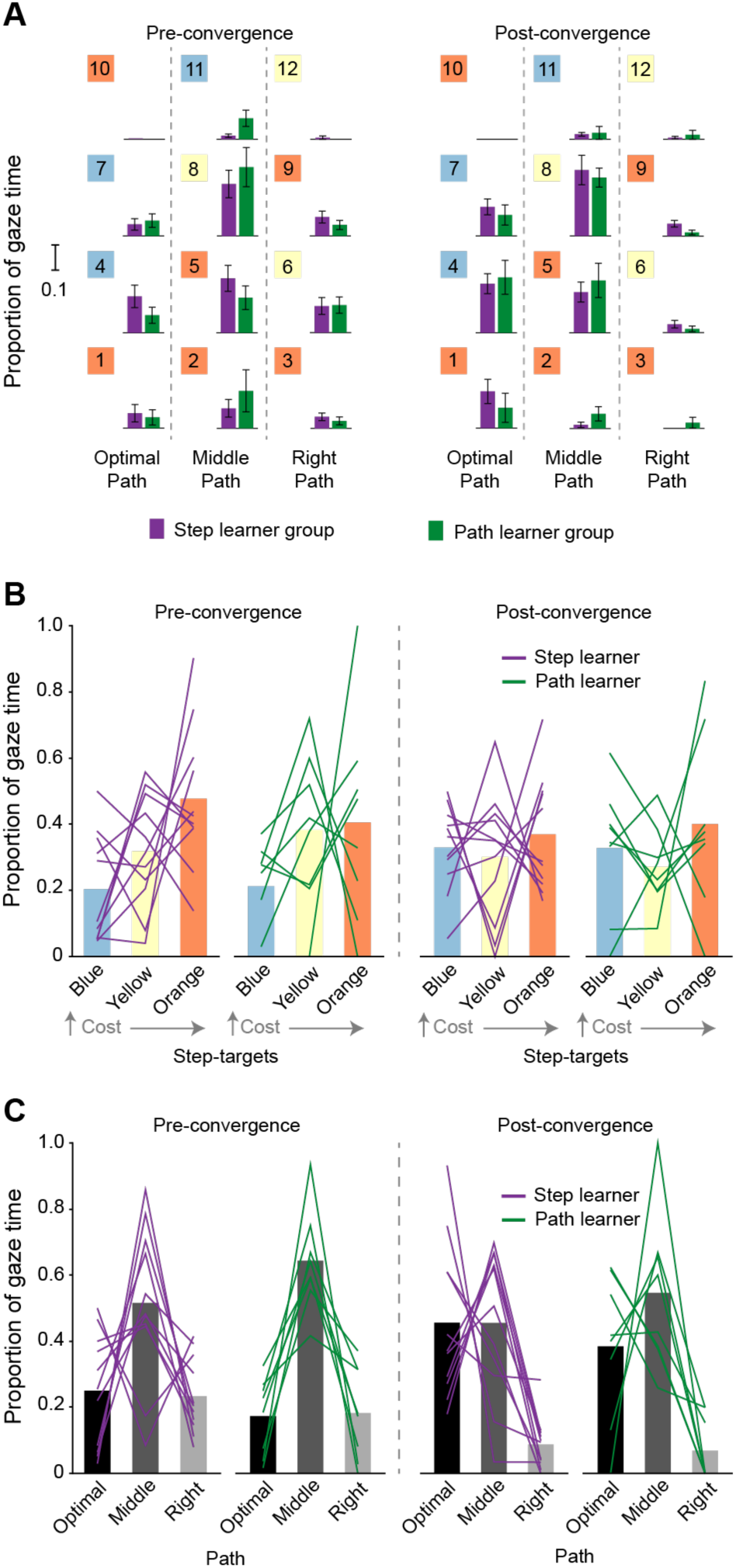
Gaze time on the coloured step-targets and paths in the learning environment. **A**: Proportion of total gaze time on each target in the environment (group means ± SE). Data arranged to illustrate the configuration of the paths, with each subpanel colour-coded and target number indicated. **B**: Proportion of total gaze time (bars) and individual participant data (lines) directed at the different coloured step-targets (group means). Lowest-cost targets are blue, whereas highest-cost targets are orange. **C**: Proportion of total gaze time (bars) and individual participant data (lines) directed at the different paths (group means). For all measures, pre-convergence includes up to five walking trials before the convergence trial, whereas post-convergence includes the convergence trial and the four subsequent trials. Data after the deliberation stage are shown in Fig. S3.

### *Path learners reduced their visual exploration after convergence on the optimal path, while step* learners did not

Although gaze time on the different coloured step-targets or walking paths did not differ between groups, it is possible that other aspects of gaze behaviour capture differences in learning. Specifically, we asked whether groups differ in how they visually explored the environment. Thus, we constructed gaze scanpaths, which represent the sequence of fixations across the coloured step-targets of the walking paths.

Gaze scanpaths looked visually distinct between groups post-convergence on the optimal walking path (**Fig. 4A**). To quantify gaze scanpaths, we calculated transition probability matrices that show the probability of a saccade occurring from one specific colour step-target to another (**Fig. 4B**). These matrices differ from the data in **Fig. 4A** in that they also include consecutive saccades to a different area of the same target and better allow for statistical comparisons. The overall pattern differed between groups post-convergence (permutation test: p = 0.026) but not pre-convergence (permutation test: p = 0.877). Visually, the data presented in **Fig. 4A** and **4B** suggest that the differences in patterns post-convergence may relate to differences in gaze exploration.

**Figure 4.**
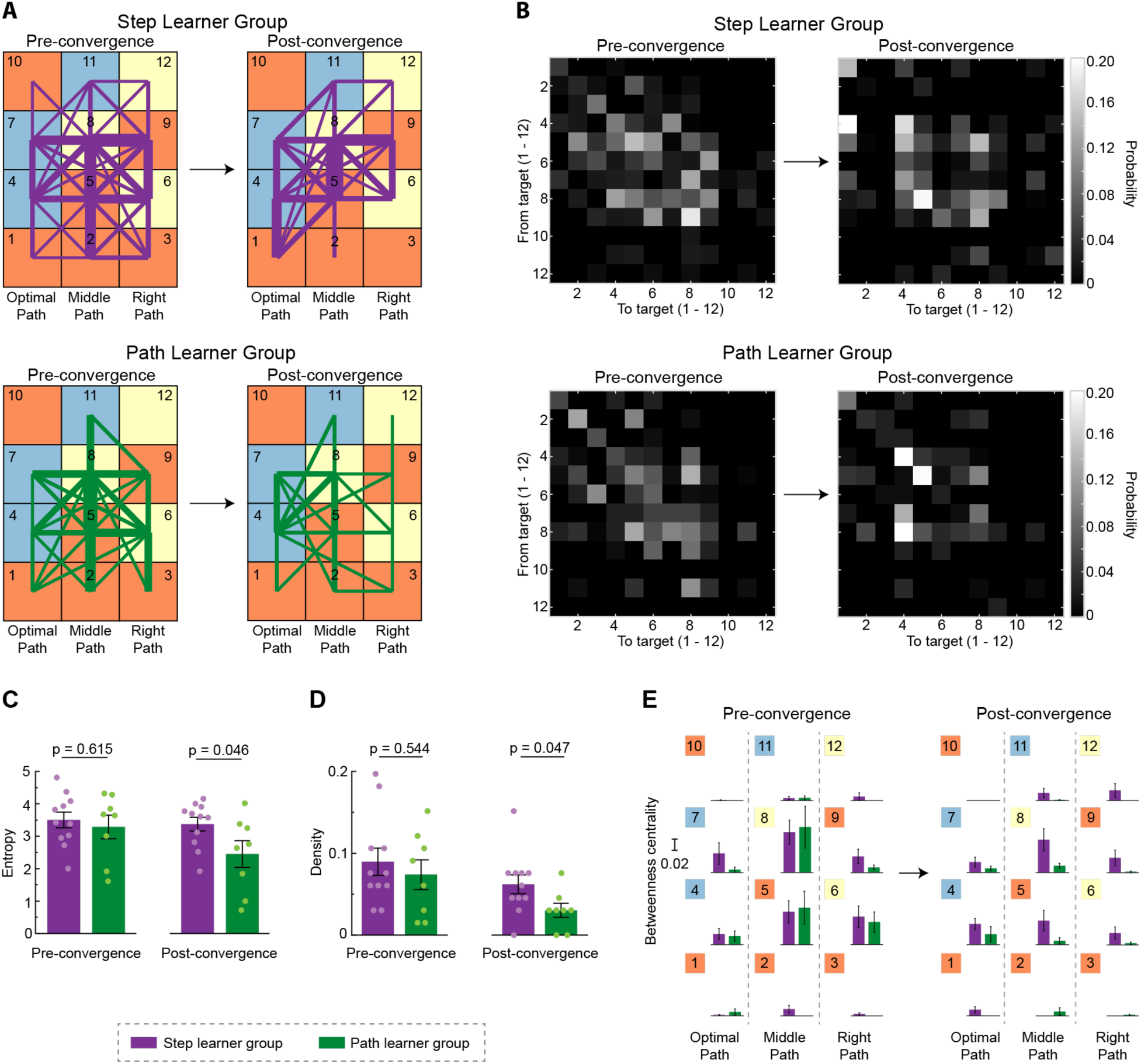
Gaze scanpaths in the learning environment. **A**: Gaze scanpaths, where lines connect consecutive fixation points in chronological order of occurrence during a trial. Fixation points are set to the centre of step-targets regardless of the actual fixation location. **B**: Transition probability matrices representing the conditional probability of a saccade occurring from a specific target (y-axis, rows 1–12) to a subsequent target (x-axis, columns 1–12). Lighter colours represent higher transition probabilities. **C**: Gaze entropy calculated from the transition probability matrices (group means ± SE). **D**: Graph density, calculated as the ratio of the number of unique connections (saccades between any two possible pairs of targets) and the total number of possible connections within the environment (group means ± SE). **E**: Betweenness centrality for each target in the environment (group means ± SE). Values are normalized to a 0– 1 scale. Data arranged to illustrate the configuration of the paths, with each subpanel colour-coded and target number indicated (like other figures). For all measures, pre-convergence includes up to five walking trials before the convergence trial, whereas post-convergence includes the convergence trial and the four subsequent trials. Data from after the deliberation stage are shown in Fig. S4.

Because there is no single method to quantify gaze exploration, we used several distinct but complementary measures. First, we calculated entropy on the transition probability matrices. This gaze entropy measures the overall uncertainty (or spatial randomness) in where a person directs gaze, or the overall spatial distribution of fixations [39,40]; larger entropy reflects greater exploration. Groups did not differ pre-convergence (**Fig. 4C**; permutation test: p = 0.615); however, the path learner group demonstrated smaller gaze entropy compared to the step learner group post-convergence (permutation test: p = 0.046). Second, we calculated a density metric, which we defined as the ratio of the number of unique connections (saccades between any two possible pairs of targets) and the total number of possible connections within the environment. Here exploration relates to the number of unique squares fixated, where higher values indicate greater exploration. Again, groups did not differ pre-convergence (**Fig. 4D**; permutation test: p = 0.544); however, the path learner group demonstrated smaller density compared to the step learner group post-convergence (permutation test: p = 0.047). Finally, we calculated betweenness centrality, a common measure in graph theory. Betweenness centrality captures how often a node lies on the shortest path between all pairs of nodes in a network, where we define a node as one of the colour step-targets. Greater betweenness centrality means less direct connections (via saccades) between step-targets and having more nodes (i.e., more targets with larger values) reflects greater exploration. Once again, groups did not differ pre-convergence (**Fig. 4E**; permutation test: p = 0.568); however, groups did differ post-convergence (permutation test: p = 0.012). Because greater betweenness centrality means that the fixation sequence passed through that step-target more often, it is also suggestive of which targets are the most meaningful (or valued), presumably because they contained information that was relevant to the decision of which path to choose. Most fixations appeared clustered around the second and third rows of targets. Collectively, all three metrics of gaze exploration show that path learners reduced their exploration relative to step learners after the convergence trial.

### Learning strategies predict step- and path-learners’ gaze and path choices in new environments

To gain insight into the contextual cues used for learning, we considered how humans and computational models responded when encountering a new environment during the transfer trials. At the end of the experiment, we asked participants about what they had learned during the learning trials and how they applied that knowledge to the second environment during the initial transfer trials. We discovered that participants of the path learner group differed. While all participants of the path learner group learned the cost of the path during the learning trials, independent of the coloured step-targets, some did not transfer this knowledge to the new environment (n = 6) to select the optimal path on the first trial. The remaining path learners (n = 3) transferred knowledge of the assumed location of the optimal path. Thus, to analyze data from the transfer trials, we considered three groups of participants: step learner group, path learner group, and path learner group with no transfer. For the step learner computational model, the agent used stored colour-cost estimates from the end of the learning trials to predict the new optimal path based on the new environmental configuration. Thus, the agent “transfers” learned knowledge about the cost of each coloured step-target to the new environment. In contrast, the path learner model used the same path-cost estimates from the end of the learning trials such that the left path is optimal. In this sense, the agent also “transfers” learned knowledge, but it is about the cost of choosing the left, middle, or right path, rather than the colours of each path. In the path learner, no transfer model, the agent does not “transfer” learned knowledge and returns to the initial conditions of the value function.

The probability of choosing a path in the first transfer trial is key to our understanding of the learning strategies. After participants walked across one of the new paths during this first transfer trial, they confirmed or denied their previous beliefs about the cost associated with each path, which could initiate the process of re-learning. Thus, we focused our analyses mainly on the first transfer trial.

Groups differed in the path they chose on the first transfer trial. Both the participant (**Fig. 5A**) and modelling (**Fig. 5B**) data show that the step learners were likely to choose the new optimal path on the first trial; participant data show that the step learner group chose the optimal path 100% of the time versus <35% for the other two groups. This indicates that step learners used colour to facilitate transfer of learning. In contrast, path learners were likely to choose the left path, which was the optimal path in the learning environment. This indicates that this group used path location to facilitate transfer of learning. The path learner, no transfer group’s preference for the middle path on the first transfer trial mimicked the overall preference of all participants on the first trial of the learning phase, supporting the notion that this group reset their behaviour upon seeing the new environment. Over repeated trials, participants in all groups adapted to the new environment and chose the optimal path. Taken together, our results suggest that people learn to use different contextual cues to predict the cost of upcoming terrains.

**Figure 5.**
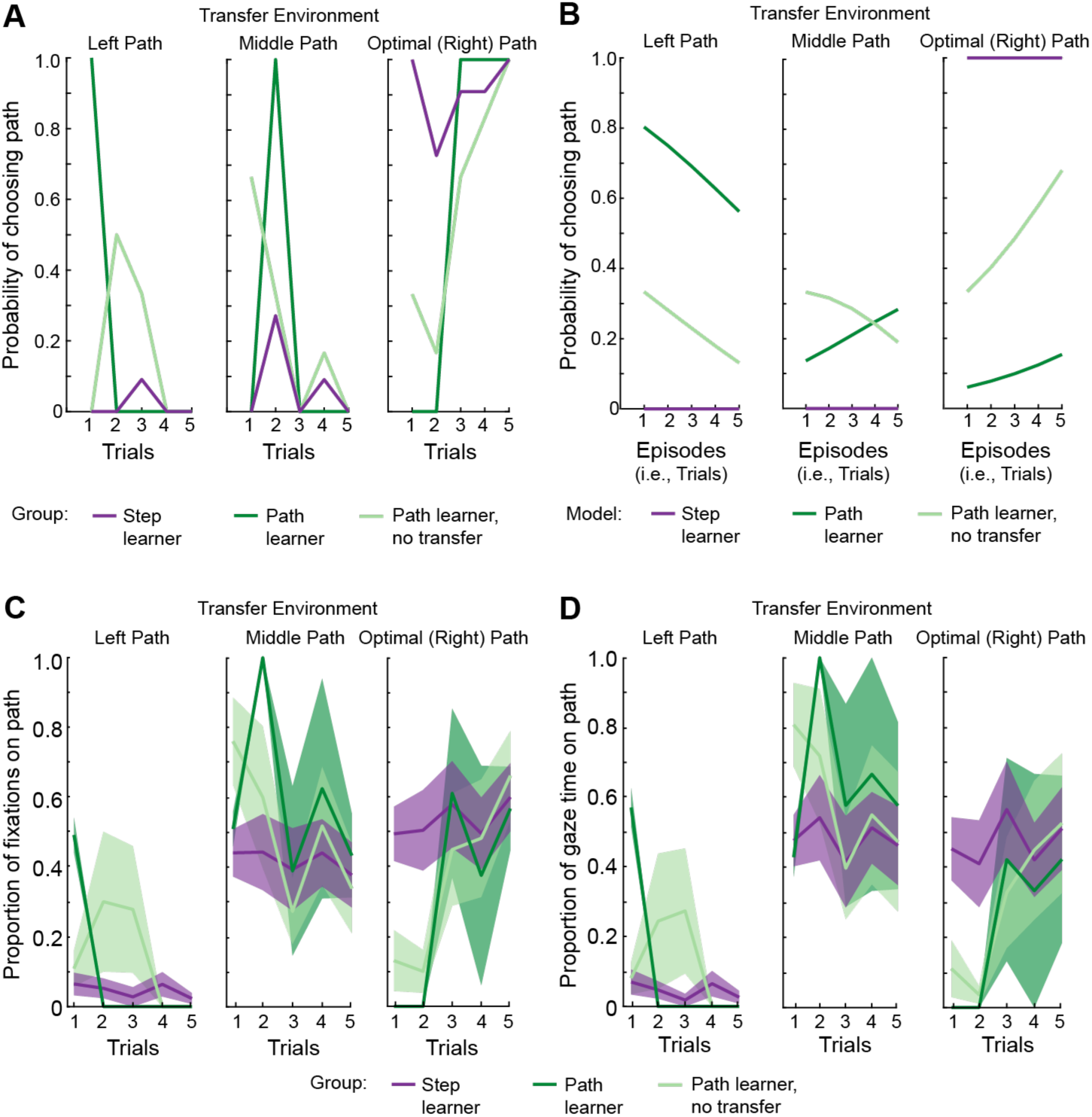
Path choice and gaze behaviour during the transfer trials. **A**: Probability of choosing a path (participant data). **B**: Probability of choosing a path (model predictions). **C**: Proportion of fixations on each path (group mean ± SE). **D**: Proportion of gaze time on each path (group mean ± SE). Gaze data from after the deliberation stage are shown in Fig. S5.

Our models largely resemble the human data for the first transfer trial but do not adequately describe subsequent path choices in the new environment. The step learner model shows 100% probability of choosing the new optimal path on the first trial, like the step learner group (**Fig. 5A,B**). In subsequent trials, some members of the step learner group explore the other two paths, presumably to confirm their initial instinct; however, our step learner model does not show this exploration. The path learner model shows a high probability of choosing the old optimal path on the first transfer trial, like the path learner group. In contrast to their respective models, both the path learner and path learner, no transfer groups rapidly learn the new optimal path.

Groups differed in their gaze behaviour during the first transfer trial. Among the three groups, step learners demonstrated a distinct ability to proactively identify the new optimal path, as reflected by a significantly higher proportion of gaze to the new optimal path during the deliberation stage on the very first trial compared to both path learner groups (**Fig. 5C, 5D**). A one-way ANOVA revealed a significant effect of learning group on the proportion of fixations directed toward the new optimal path (F_2,17_ = 8.12, p = 0.0033, *η*_p_^2^ = 0.94). Specifically, the step learner group directed 49.4% (SE = 6.9%) of their fixations toward the new optimal path. In contrast, the path learner group directed 0% (SE = 13.2%) of their fixations toward this path, while the path learner group (no transfer) directed only 13.1% (SE = 9.4%). Similarly, we identified a significant difference in the proportion of total gaze time on the new optimal path (F_2,17_ = 4.59, p = 0.0254, *η*_p_^2^ = 0.35) between groups. The step learner group spent 45.3% (SE = 7.6%) of their gaze time on the new optimal path, whereas the path learner group spent 0% (SE = 14.6%) and the no-transfer group spent 11.1% (SE = 10.3%). Overall, gaze behaviour reflected beliefs about the cost of path choices during the first transfer trial.

## DISCUSSION

Humans and other animals must learn to traverse a wide range of environments to ensure survival. The choice of which route to navigate is likely based on many factors, including stability, time constraints, and energetic cost. Here, we demonstrate how people learn to predict the cost of new terrains and use those predictions to guide path choices. Both the human experiment and modelling revealed that our participants used one of two distinct learning strategies. One group learned the total cost of each path based on its location in the environment, updating their prediction of the optimal path with each choice. The other group learned the cost associated with each individual step based on the colour of the step-target, updating their prediction of the optimal path through summation of their steps. This step-based strategy led these participants to learn the optimal path faster and generalize to a new environment better. In addition, path learners reduced gaze exploration relative to step learners after converging on the optimal path. Taken together, our results show that people learn to minimize energetic cost when making path choices, and how they assign costs to environmental cues—whether to individual steps or entire paths—shapes their gaze and walking decisions.

Our results establish that people can learn to choose walking paths to minimize energetic cost. Step learners demonstrate that a person can sum costs across multiple steps, which allows them to predict which future step locations to select to minimize cost in a variety of environments. In contrast, path learners demonstrate that a person can integrate cost over an entire (short) path. However, this strategy is less flexible and is perhaps only suited for predicting the least costly path when travelling in frequented areas where the available paths generally do not change from day-to-day. How a person solves a temporal credit assignment problem may drive the different learning strategies. In both cases, a person must be able to quickly sense cost and, despite sensory delays, assign credit to the source of that cost. Our results show that step learners equated cost with individual steps, whereas path learners equated cost with entire paths, suggesting that step learners can assign credit with finer temporal resolution. That people minimize cost via their path choices builds on the findings that people can alter step frequency [17], step width [14], or walking speed [4,12] to minimize cost. Thus, there are a range of parameters the nervous system can control to ensure that regardless of the environment, energy is saved. How it exploits any combination of these parameters, in any given situation, remains an avenue for future research.

The ability of our models to capture the learning process suggests that the brain may use reinforcement learning to optimize path choices. Iterative updating of cost estimates through repeated exploration of the different walking paths led to both the models and human participants learning to exploit the optimal path. Despite relying on different contextual cues, our models indicate that the two groups still used a common reinforcement learning mechanism. However, the subtle distinction between the two models provides insight into the potential reason for why step learners were faster than path learners at finding the optimal path. Path learners only updated their cost estimates of the path they chose. However, step learners updated the cost of stepping on individual terrains, which means they could apply their cost estimates to the other paths with identical features. Thus, their cost update occurred more frequently. Overall, reinforcement learning may represent a universal framework for walking-related learning [18,21] and serve an important role in the training and control of humanoid robot locomotion [41].

Despite their success at capturing the learning process, our simple reinforcement learning models could not fully explain the walking behaviour of path learners across the transfer trials. Both path learners and the path models chose a non-optimal path in the first transfer trial, as expected. However, participants in both path learner subgroups discovered the new optimal path significantly faster than our models (**Fig. 5**). Standard reinforcement learning algorithms struggle to quickly unlearn cached spatial values; they adapt slowly by continuously overwriting old value functions with new ones. Human participants, however, converged to the new optimal path by the third or fourth trial. When path learners experienced a large reward prediction error—where the expected cost drastically differed from the actual energetic penalty received—they did not slowly update their old policy. Instead, this large error likely prompted the nervous system to discard the outdated spatial context and initiate a search for new environmental rules [24,42,43]. A model with an adaptive learning rate or context-switching mechanism could potentially capture this behaviour, allowing large prediction errors to drive rapid updating or resetting of existing value estimates. Nonetheless, participants in the path learner subgroups reported realizing that step-target colour associated with a cost as they continued to experience the transfer trials, likely because it was easier to learn in that environment given the path configurations. This awareness would contribute to faster learning than the path learner models predicted. Ultimately, this demonstrates that human walking relies heavily on the rapid evaluation of prediction errors not just to tune movements, but to switch entirely between discrete sensorimotor contexts.

In the real world, different contextual visual cues facilitate identification of the current environmental state and inform subsequent motor decisions. However, contextual cues in our experiment—as in the real world—were not clearly defined and thus, participants had to infer how the cost associated with their actions mapped onto the environment [42]. Our step learners used the colour of the step-targets as the contextual cue, which eliminated the need to learn the cost of all 12 step-targets in the environment and thus, is an efficient strategy. It also enables the creation of cognitive rules that a person can later reuse in different environments [44]. In contrast, path learners learned the path’s location in the environment as the contextual cue. Thus, even when exposed to the same environment, individuals may form fundamentally different representations of its energetic consequence. Although using either contextual cue can successfully lead to learning the optimal path, only step-target colour is appropriate for generalizing learning to new environments because it is a more flexible strategy. Indeed, when facing a new environment, step learners were able to successfully choose the new optimal path on their very first attempt. In contrast, path learners failed on their first attempt; some rigidly selected the spatial location of the previous optimal path, while others did not transfer any learned information. These results demonstrate the importance of how determining the correct contextual cues can improve knowledge transfer when making motor decisions in a new environment [42,45,46]. With greater practice and exposure to different environments, or an appreciation of the benefit to generalizing, we speculate that path learners would have eventually learned the colour-step-cost relationship, much like we assume humans have done with different terrains throughout development.

Gaze exploration reflected how people learned to predict cost. Step learners continued to visually explore the environment after converging on the optimal path, whereas path learners demonstrated less exploration in comparison (**Fig. 4**). Because the environment disappeared between walking trials, and we did not inform participants about whether the environment would change, we propose that the need to reduce uncertainty of the environment drives gaze of both groups [26]. The greater exploration seen with the step learners was likely because they were summing the cost of individual terrains, which were scattered across the environment, as part of a decision algorithm to estimate path costs. Path learners have less need to scan if they assume energetic consequences are related to location. Interestingly, gaze scanpaths, not gaze times, explained the differences between groups. We suggest that the colours and paths in our experiment were simple and easy to distinguish and thus, maintaining fixation was not as important as exploring where different targets were located. In other words, in our experiment, the role of gaze is more about reducing the uncertainty of the decision landscape than reducing visual uncertainty of stimuli. The former demands gaze exploration [32], while the latter demands gaze exploitation [25,28]. Whether we would observe group differences in gaze times on targets or paths with real terrains, which are more visually complex and present greater uncertainty, is unclear. Nonetheless, our results suggest that gaze scanpaths can provide a direct readout of a person’s cognitive strategy for deciding where to walk.

Although our results provide important insights, our experiment has limitations. First, we did not directly measure energy cost. However, the exoskeletons produced three distinct levels of leg resistance (**Fig. S6**), and we have previously used them to precisely manipulate the energetic cost of walking [17]. Second, it was not possible to determine the exact time that a participant made their decision of which path to take. For our gaze analyses, we assumed participants had made their decision by the time they initiated the first step to start walking toward their choice. We based this assumption on the fact that participants always made an initial forward step when they chose the middle path and a slightly diagonal initial step when choosing the left or right paths. In support of this assumption, we observed different gaze behaviour after step initiation compared to before (**Figs. S2 – S5**). Third, we had reduced statistical power for some key findings because of the unexpected split into different learning groups, particularly in relation to the transfer trials. However, we were still able to show meaningful statistical differences between groups across a range of measures.

Overall, our findings highlight how humans can minimize energy when negotiating complex terrain. People can learn to predict optimal walking paths by associating different visual contextual cues with internal cost consequences through a common mechanism of trial and error. Our results also demonstrate that how gaze is directed to explore the terrain ahead reflects different learning strategies. Ultimately, mapping the relationship between visual contextual cues and physical consequences like energetic cost means that people can construct highly effective models of the environment. This approach allows the brain to act predictively, reducing both environmental uncertainty and the energetic cost of navigating the world.

## METHODS

### Participants

Twenty-four healthy adults (10 females, 14 males; mean age = 26.6 ± 4.8 years) participated in this experiment. We excluded one participant due to equipment issues and three others for failing to follow instructions (i.e., avoiding bending the knee while walking or intentionally and excessively varying their gait rather than trying to find the optimal path). Thus, we analyzed data from 20 participants. Participants had no known visual, neurological, muscular, or joint disorders that could affect walking or gaze behaviour. The Research Ethics Board at Simon Fraser University approved the study protocol, and participants provided informed, written consent prior to the experiment.

### Experimental set-up

Participants performed a visually guided walking task in which they were exposed to two different environments and had to choose to walk across one of three paths while wearing an exoskeleton on both legs. Each path consisted of four 40 x 44 cm (width x length) coloured step-targets (blue, yellow, or orange) in a unique configuration (**Fig. 1**). We displayed the environments on a black mat using an LCD projector (Epson EX7200). To minimize environmental references and improve path visibility, we conducted the experiment under low light conditions (∼0.3 lux, simulating moonlight). Two Optotrak Certus motion capture cameras (Northern Digital, Waterloo, ON, Canada) positioned perpendicular to the walking path recorded infrared-emitting markers attached to the participant’s head, chest, and midfoot (second to third metatarsal) at a sampling frequency of 100 Hz. A Tobii Pro Glasses 3 mobile eye tracker (Tobii Technology Inc., Reston, VA, USA), synchronized with the motion capture system, recorded gaze data at 100 Hz. We calibrated the eye tracker before the walking trials according to the Tobii Pro Glasses user manual and monitored accuracy throughout.

### Exoskeleton hardware and controller

To manipulate the energetic cost of walking, we used robotic exoskeletons attached to each leg of the participants (**Fig. 1A**) [17,47]. Each leg piece of the exoskeleton weighed approximately 1.1 kg and consisted of a custom carbon fiber shell paired with a steel gear train, which was connected to an off-the-shelf rotary magnetic motor (BLDC40S-10A, NMB Technologies Inc.). We secured the exoskeletons above the ankle, above and below the knee joint, and at the mid-thigh. In addition to the leg pieces, participants wore a 4.5 kg backpack containing the control and power electronics [47]. We also developed a box controller with four buttons, connected to an Arduino Due microcontroller (Arduino, Somerville, MA, USA) via a cable. This controller allowed us to adjust the exoskeleton’s resistance torque in real time based on the coloured target a participant stepped on.

The exoskeleton’s resistive torque increased immediately after a participant stepped on a coloured target, with orange step-targets adding approximately 9 Nm of torque, yellow step-targets adding 6 Nm, and blue step-targets adding 2 Nm. The exoskeleton’s resistance affected mostly the swing phase of the gait cycle (**Fig. S6**). To change the torque, an experimenter pressed a button on the box controller corresponding to the step-target’s colour as the participant stepped on each target. Participants perceived the change in resistive torque beginning in the final portion of the lead leg’s swing phase (as their foot landed) and continuing until near the end of the trail leg’s swing phase (**Fig. S6**). Based on the work of Selinger et. al [17], we calculated that these torques would create a total energetic cost of walking of 5.2 W/kg for the orange step-targets, 4.9 W/kg for the yellow step-targets, and 4.3 W/kg for the blue step-targets. The exoskeleton transforms the characteristic low angular velocity of the knee joint into a higher angular velocity at the motor through a gear train [17]. The rotational motor motion in the motor’s rotor induced voltage in the motor’s windings, and once an experimenter pressed a button, that voltage was transformed into electrical current. The induced electrical current generated a magnetic field that created a resistive torque at the knee joint.

### Experimental protocol

For each trial, participants started from a standing position approximately 1.5 m from the paths. We instructed participants to focus on a fixation cross until the environment image appeared one second later; the fixation cross was positioned in the centre of the where the paths would appear. After the cross disappeared, participants had one second to visually explore the paths from a stationary position before an auditory cue signaled them to begin walking. Participants could take up to two steps before reaching the paths. We opted to give participants two steps as it would allow them to reach the lateral paths without having to make awkward, wide steps that would increase the overall cost of walking. In addition, the initial one second of stationary viewing and two walking steps available prior to the paths mimicked natural walking situations where people can see available paths multiple steps in advance. Participants were unaware of the colour-specific penalties but were told “the braces on your legs will sometimes resist your motion as you walk”. The exoskeleton resistive torque was reset to baseline at the end of a trial while participants returned to the start position.

We provided the following instructions to each participant: “For each walking trial, you must pick one path to walk across. Once you start walking across that path, you cannot change paths in the middle, and you must step once on each of the four targets along the path that you choose. You are free to choose whichever path you want. Your goal is to find the most cost-efficient (least effortful) path to walk across.”

After completing 25 learning trials where each path in the environment had a mix of coloured step-targets, we altered the environment such that each path consisted of a single colour (**Fig. 1B**). Participants then completed five transfer trials in this new environment. An experimenter recorded the path choice of each participant for each trial. At the end of the walking trials, we asked participants to identify the least effortful path from both the learning and transfer trials and to describe how they applied their learning from the first environment to the second. We specifically asked them: “Can you tell me what the least costly paths were for the first and second environments?” Once they responded, we asked: “During the walking trials of the first environment, did you realize that the colours of the targets dictated the brace’s resistance?” After they replied, we asked our final question: “When you saw the second environment for the first time, did you have any assumptions about what was the least costly path? Why?”

### Data and statistical analyses

For the learning trials analysis, we divided our sample into two sub-groups based on their responses to our questions about what they learned and what they transferred to the new environment. This included a step learner group (n = 11), who learned the colour-cost penalty relationship and applied this knowledge in the new (transfer) environment, and a path learner group (n = 9), who identified the least costly path but did not learn the colour-cost relationship. For the transfer trials analysis, we kept the step learner group the same (n = 11) but subdivided the path learner group based on whether they transferred knowledge to the new environment. Some participants of this group transferred the optimal path location context to the new environment (n = 3). We continue to refer to this group as the path learner group. Other participants, which we refer to as the path learner, no transfer group (n = 6), did not transfer any context to the new environment (i.e., they started the learning process again). We used JMP software, version 19 (SAS Institute Inc., Cary, NC), for our standard parametric statistical analyses and MATLAB (Version 2025a, The MathWorks, Natick, MA) for our permutation tests and other analyses as described below, each with an alpha level of 0.05. Following a significant main effect or interaction, we used Tukey’s post hoc tests, where appropriate.

To determine if one group learned the optimal path at a faster rate, we used a binomial generalized linear mixed model. In the statistical model, path choice (coded as 1 = optimal path, 0 = other path) served as the response variable, group (step learners and path learners) and trial (1 to 25) served as fixed effects, and participant served as a random effect.

To analyze gaze data, we first used GlassesViewer [48] and a method identical to da Eira Silva and Marigold [30,31] to extract fixations. We detected gaze fixations with the slow-phase classifier described in Hessels et al. [49] that uses an adaptive velocity threshold based on estimated gaze velocity (classifier parameters: 5000 deg/s start velocity threshold; 50 ms minimum fixation duration; lambda slow/fast separation threshold of 2.5; 8 s moving window). We defined fixations as the times during which a target or region on the ground stabilized on the retina. We used the 30 Hz eye tracker video with the gaze location superimposed on the image to verify the presence and location of fixations. To quantify general gaze behaviour, we calculated the number of fixations and gaze time (i.e., sum of fixation times) on each step-target (and path).

In the learning trials, we separated gaze metrics into pre- and post-convergence on the optimal path. To define these gaze analysis windows, we used the first of three consecutive optimal-path choices as an operational reference trial, which we refer to as the convergence trial. We chose three consecutive trials because the chance of a participant randomly choosing the optimal path three times in a row is 3.7%. Thus, this choice rule provides a statistically sound marker of intentional exploitation and an indication that participants may have learned (or started to learn) the optimal path (**Fig. S1**). However, this rule does not imply that learning ended or that participants subsequently chose the optimal path exclusively. One of the participants did not pick the optimal path three times in a row, even though they were able to identify the optimal path after the trials ended. Thus, we excluded this participant from all analyses where we divided the data between pre- and post-convergence. Pre-convergence included the five trials immediately preceding the convergence trial and post-convergence included the convergence trial plus the subsequent four trials. However, we excluded the very first learning trial, when applicable, because participants do not have knowledge of the consequences of stepping on each target at this stage and removing the trial accounts for an initial familiarization.

In this study, we were interested in the decision-making process. Due to the nature of the walking task and instructions, participants always made an initial forward step when they chose the middle path and a slightly diagonal initial step when they chose the left or right paths. These behaviours strongly suggest that participants had decided on the walking path by the time their foot raised off the ground to take the first step. Thus, we refer to the time between the appearance of the environment and step initiation as the deliberation stage. We defined step initiation as the time of toe-off from the ground of the first step to initiate walking. To determine toe-off, we first filtered kinematic data using a 6-Hz low-pass Butterworth algorithm. Next, we used a midfoot marker located on the body of the third metatarsal bone to calculate the maxima vertical foot velocity using the foot velocity algorithm described in [50]. Since our hypotheses relate to the decision-making process, we report deliberation stage data in the main manuscript and data from after step initiation (until the first step onto the chosen path, which we refer to as the approach stage) in Supplementary Material. Data from the approach stage reflects gaze behaviour after the walking decision.

For the gaze analysis, we first asked whether groups demonstrated a preference for where they looked during the deliberation stage of the walking task. We compared the proportion of gaze time on the coloured step-targets (blue versus yellow versus orange) between groups (step learner versus path learner) and across time (pre- versus post-convergence) using a three-way Group x Time x Step-target colour) ANOVA. Furthermore, we compared the proportion of gaze time on each path (optimal path versus middle path versus right path) between groups (step learner versus path learner) and across time (pre- versus post-convergence) using a three-way (Group x Time x Path) ANOVA.

To determine differences in gaze exploration between groups, we applied graph theory metrics to quantify the structural dynamics of gaze. First, we constructed a transition probability matrix for each participant for both the pre- and post-convergence trial windows. This 12 X 12 matrix represents the conditional probability of a saccade occurring from a specific source target (node i) to a subsequent destination target (node j). The matrices also captured self-transitions (consecutive fixations within different areas of the same target). The transition probability *p_ij_* is calculated as:

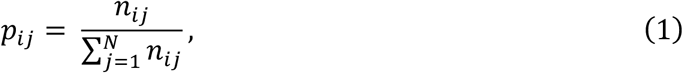

where *n_i_*_j_ represents the total number of saccades from node *i* to node *j*, and the denominator represents the total number of saccades originating from node *i*.

Second, we calculated the Shannon gaze entropy (*H*) of the transition matrices to quantify the overall predictability and randomness of the participants’ scanpaths. We used:

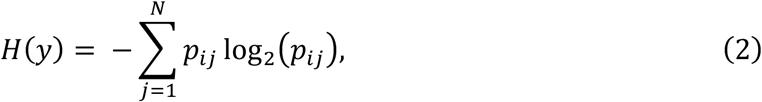

where *p_i_*_j_ is the transition probability from node *i* to node *j*.

Third, we calculated network density, defined as the ratio of the number of unique observed connections (saccades between any two targets) to the total number of theoretically possible connections within the environment. Because our network is directed, the density (*D*) is calculated as:

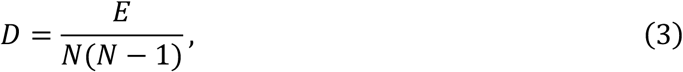

where *E* is the number of unique directed edges (saccade trajectories) and *N* is the total number of step-targets (*N* = 12). Higher density values indicate that a participant visually explored a greater number of unique step-target pairings within the environment.

Finally, we calculated the normalized mean betweenness centrality across all nodes, which quantified the degree to which specific step-targets act as central ’hubs’ for visual scanning behaviour. Betweenness centrality captures how often a specific step-target lies on the shortest path between all other pairs of nodes in the saccadic network. This metric assumes that targets with high centrality act as critical bottlenecks or information hubs that the gaze sequence must frequently pass through. We calculate the betweenness centrality, *BC*(*υ*), for a specific target node *υ* as:

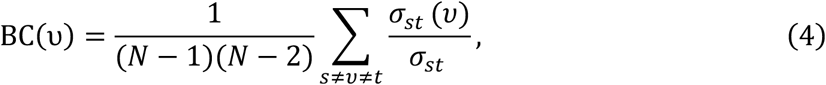

where *σ_st_* is the total number of shortest paths from node *s* to node *t*, *σ_st_* (*υ*) is the number of those paths that pass directly through node *υ*, and *N* is the total number of nodes in the network (*N* = 12). We normalized the values to the maximum possible number of directed shortest paths excluding the node itself, bounding the metric between 0 and 1. Higher betweenness centrality values indicate that a target was highly meaningful and structurally integral to the participant’s path-selection strategy.

To account for non-normal data distributions and unequal sample sizes (n = 11 vs. n = 9), we evaluated group differences in the graph-theory metrics using non-parametric permutation tests (50,000 iterations). For each scalar metric (density, betweenness centrality, gaze entropy) within each phase (pre- and post-convergence), we calculated the observed absolute difference between the group means. The permutation test uses the participant’s data from both groups to create the random distribution that will later be used to determine if the probability of the difference between groups is random. The p-value was defined as the proportion of permutations where the pseudo-difference met or exceeded the observed difference. To compare the overall spatial structure of the transition probability matrices, we utilized a similar permutation approach, calculating the sum of absolute differences between the mean matrices of the two groups.

For the transfer trials gaze analysis, we used one-way ANOVAs to compare the proportion of fixations and total gaze time directed toward the newly established optimal path across the sub-groups during the first transfer trial. We opted to use only the first trial in our analysis because it represents a true transfer test. After participants walked across one of the new paths during this first transfer trial, they could confirm or deny their previous beliefs about the cost associated with each path. Thus, learning can confound subsequent trials.

### Reinforcement learning models

We tested whether reinforcement learning models could describe the human path choice behaviour. We compared two models that share a cost-update rule, a path-choice rule, and the same three fitted parameters. They differed in whether they learned costs for entire paths or costs for colours that they could reuse across paths. The task environments matched the learning and transfer environments of the human experiment, where each of the three paths had four coloured step-targets (**Fig. 1B**). The colour costs were fixed to *c_blue_* = 4.3, *c_yellow_* = 4.9, and *c_orange_* = 5.2, which represent our estimates of the estimated energetic cost (W/kg) produced by the exoskeleton resistive torques for the different coloured step-targets. To derive these values from the resistive torques generated in our experiment, we used the relationship between resistive torque and energetic cost established in the human experiments of Selinger et al. [17].

The path learner model stores one estimated cost for each of the three paths, *Q_t,k_*. The initial estimates of the path costs are set to the mean of the path costs, where the cost of each path is the sum of each coloured step-target. The estimated cost, *Ĉ*, of path *k* (where 1 = left path; 2 = middle path; 3 = right path) on episode (or trial) *t* is:

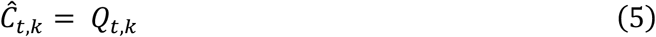

The next path-cost estimate is an update under the model’s current choice probabilities *P*:

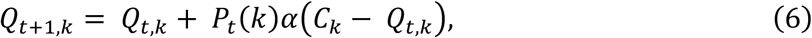

where *C_k_* is the cost of path *k* and *α* is a constant learning rate.

The step learner model stores colour costs *V_t,blue_*, *V_t,yellow_*, and *V_t,orange_*, where the initial estimates of the colour costs are set to the mean of the colour costs.

It estimates the cost of each path from the estimated colour costs:

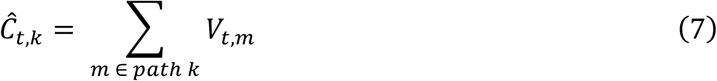

If colour *m* (blue, yellow, or orange) appears *n_k_*_,*m*_ times on path *k*, then choosing path *k* would update the colour-cost estimate *V*′_*t*,*m*_ as:

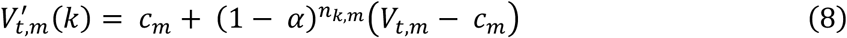

The next colour-cost estimate for the step learner model is:

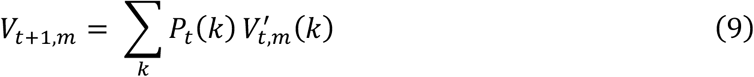

Both the path learner and step learner models update by averaging over all possible path choices weighted by the model’s own choice probabilities. The probability *P* of choosing path *k* on trial *t* is determined using a softmax decision rule:

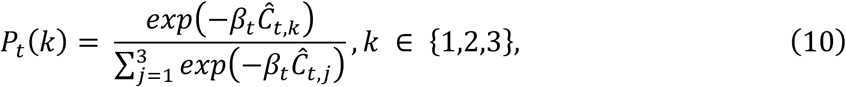

where index *j* sums over all three alternatives in the denominator so that their probabilities sum to one, and *β_t_* adjusts the choice sensitivity. The negative before *β_t_* means that a lower estimated cost gives a larger choice probability. Choice sensitivity increases linearly across trials such that early choices are weakly tied to learned values, while later choices are more decisive. *β_t_* is thus defined as:

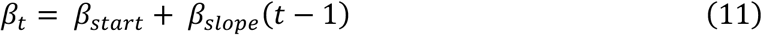

where constant *β_start_* determines the initial balance between exploration and exploitation (the lower the value, the more likely the agent chooses to explore) and constant *β_slope_* determines the per-trial increase in *β_t_*.

We fit our *α* and *β* model parameters to our experimental data (including the learning trials of both step and path learners). We used the MATLAB optimization function *fminsearch* (Nelder-Mead simplex algorithm) to search for the best-fitting *α* and *β* parameters. We constrained simulations to have an *α* between 0 and 1, a *β_start_* between 0 and 60, and a *β_slope_* between 0 and 3. The objective function calculated the sum of squared errors between the fitted data and observed average data for each group, summed together. This resulted in an *α* of 0.03999, a *β_start_* of 2.39909, and a *β_slope_* of 0.19440. Both models used these three parameters, which were the only fitted parameters.

For the new (transfer) environment, all models used the same *α*, while *β_t_* continued to change each trial from where it ended in the learning trials of the original environment. Some of the path learners (n = 3) transferred knowledge of the assumed location of the optimal path. Thus, the path learner model starts in the new environment with the final estimates of the path costs from the original (learning) environment. In this sense, the agent “transfers” learned knowledge about the cost of choosing the left, middle, or right paths. However, several participants in the path learner group did not transfer this knowledge to the new environment (n = 6) to select the optimal path on the first trial. Thus, we developed a path learner, no transfer model, in which the model starts with initial estimates of the path costs set to the mean of the summed path costs of the new environment. The step learner model starts in this new environment with the final colour-cost estimates from the original (learning) environment. The model uses the stored colour-cost estimates from the end of the learning trials to predict the new optimal path based on the new environment configuration. Thus, the agent “transfers” learned knowledge about the cost of each coloured step-target to the new environment.

## Author contributions

**Vinicius da Eira Silva**: Conceptualization, Methodology, Investigation, Formal analysis, Software, Visualization, Writing – original draft, Writing – review & editing. **Jessican C. Selinger**: Conceptualization, Methodology, Formal analysis, Software, Writing – review & editing. **J. Maxwell Donelan**: Conceptualization, Methodology, Formal analysis, Software, Writing – review & editing. **Daniel S. Marigold**: Funding acquisition, Conceptualization, Methodology, Formal analysis, Software, Visualization, Supervision. Writing – original draft, Writing – review & editing.

## Acknowledgements

The authors thank Dr. Sina Mehdizadeh for help with initial modelling, Dr. Jeremy Wong for help with early set-up of the exoskeleton, Qi Quang Weng for help with calibrating the exoskeleton, Dr. Milad Hafezi for help with Arduino coding, and Ian Bercovitz for statistical consulting.

