## Supplementary Material for "How humans learn the energetic costs of new environments to guide walking decisions"

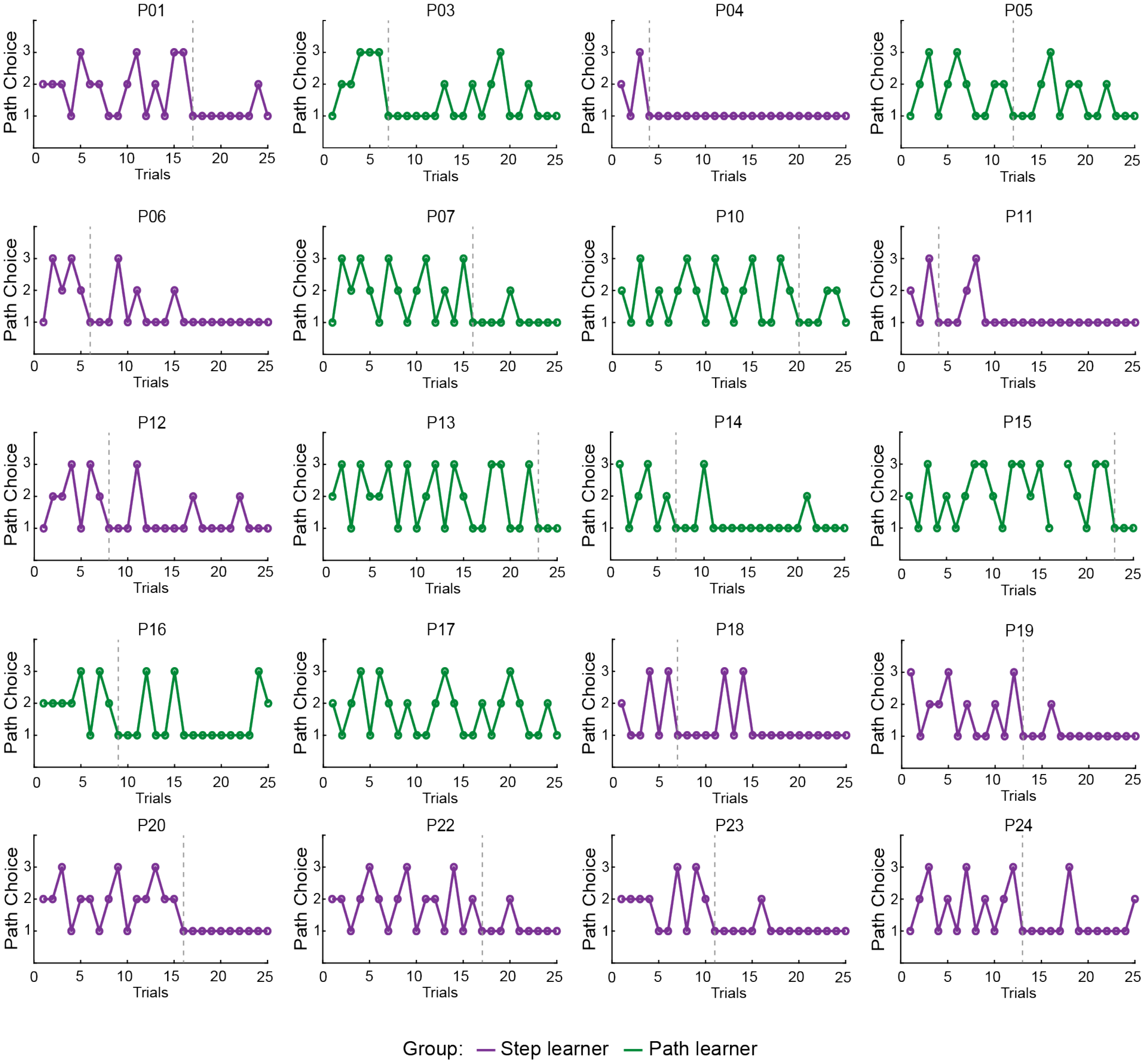


**Figure S1.** Path choices for each participant during learning trials. 1 = left path (optimal path); 2 = middle path; 3 = right path. Dashed vertical line indicates the convergence trial on the optimal path.

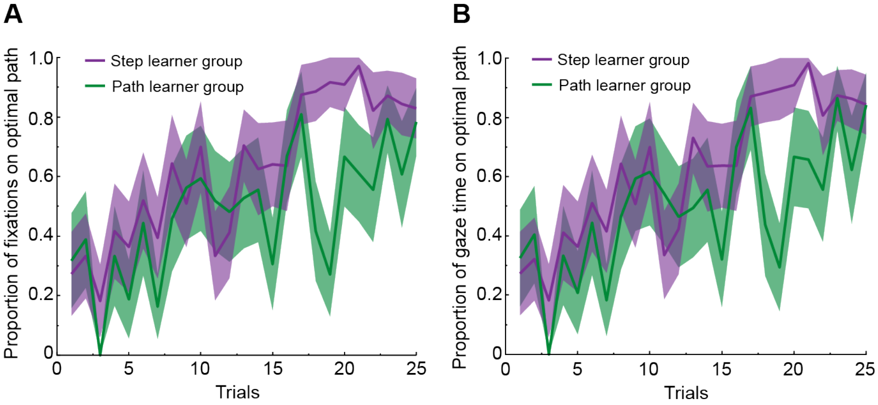


**Figure S2.** Gaze directed to the optimal path during learning trials for the approach stage. The approach stage, occurring after the deliberation stage, is defined as the time from step initiation (toe-off from the ground of the first leg to step) until the first step onto the chosen path. **A:** Proportion of fixations to the optimal path across trials during the approach stage (group mean ± SE). **B:** Proportion of gaze time on the optimal path across trials during the approach stage (group mean ± SE).

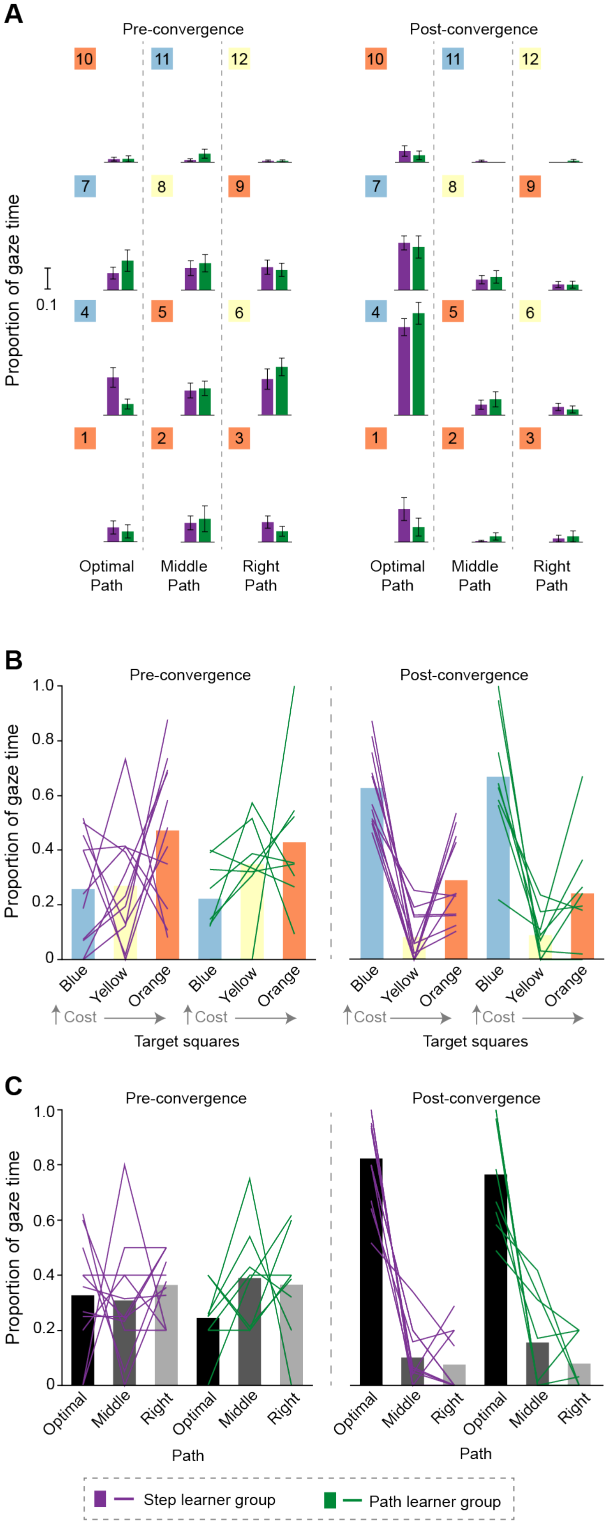


**Figure S3.** Gaze time on the coloured step-targets and paths during learning trials for the approach stage. **A**: Proportion of total gaze time on each target of the three paths (group means ± SE). Data arranged to illustrate the configuration of the paths, with each subpanel colour-coded and target number indicated. **B**: Proportion of total gaze time (bars) and individual participant data (lines) directed at the different coloured step-targets (group means). Lowest-cost targets are blue, whereas highest-cost targets are orange. **C**: Proportion of total gaze time (bars) and individual participant data (lines) directed at the different paths (group means). For all measures, pre-convergence includes up to five walking trials before the convergence trial, whereas post-convergence includes the convergence trial and the four subsequent trials.

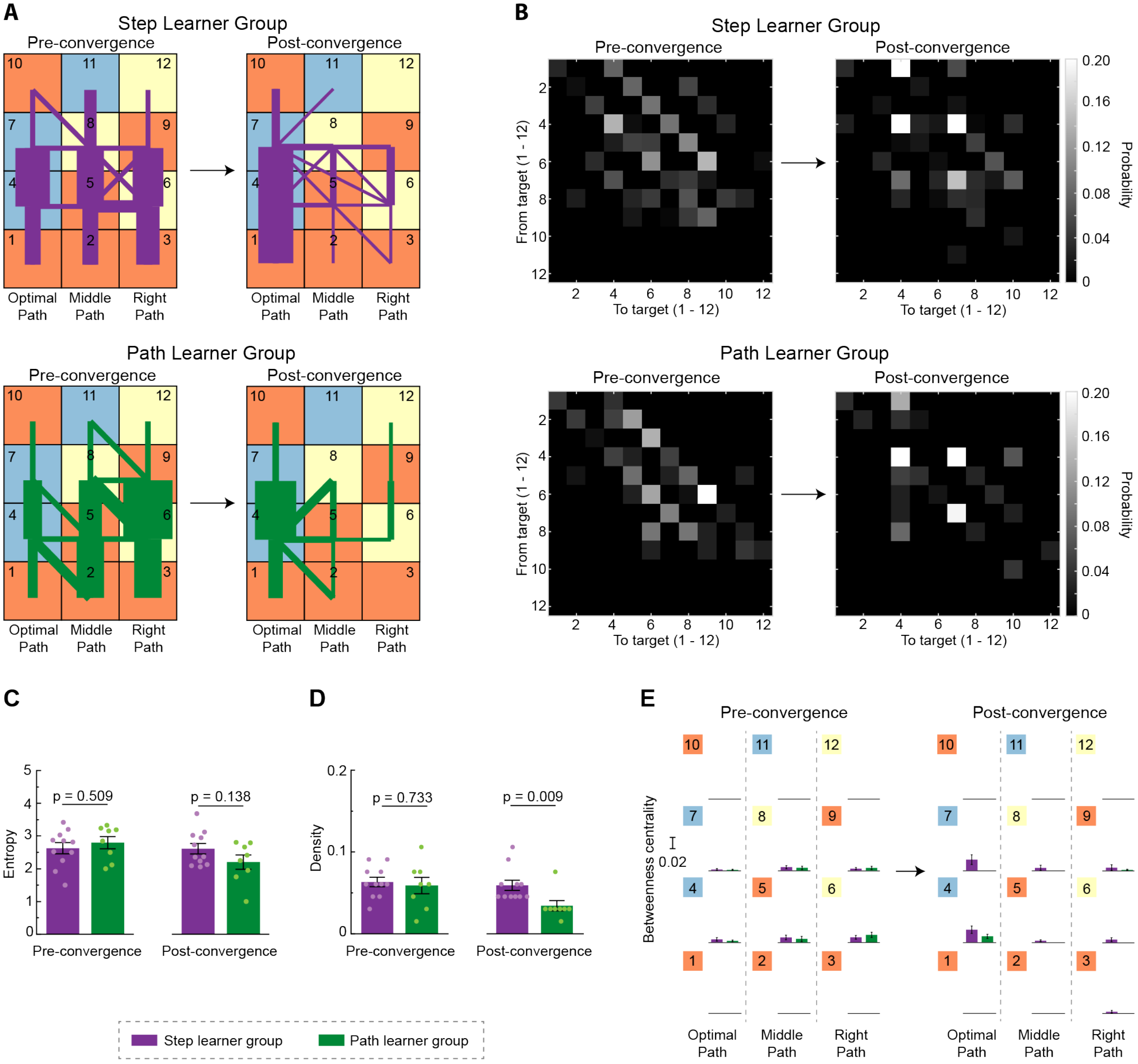


**Figure S4.** Gaze scanpaths during learning trials for the approach stage. **A**: Gaze scanpaths, where lines connect consecutive fixation points in chronological order of occurrence during a trial. Fixation points are set to the centre of step-targets regardless of the actual fixation location. **B**: Transition probability matrices representing the conditional probability of a saccade occurring from a specific target to a subsequent target. Lighter colours represent higher transition probabilities. Groups did not differ pre-convergence ($p = 0.573$) or post-convergence ($p = 0.528$). **C**: Gaze entropy calculated from the transition probability matrices (group means ± SE). **D**: Graph density, calculated as the ratio of the number of unique connections (saccades between any two pairs of targets) and total number of connections (group means ± SE). **E**: Betweenness centrality for each target (group means ± SE); values normalized to 0–1. Data arranged to illustrate configuration of paths, with each subpanel colour-coded and target number indicated. Groups did not differ pre-convergence ($p = 0.938$) or post-convergence ($p = 0.088$). For all measures, pre-convergence includes up to five walking trials before the convergence trial, whereas post-convergence includes the convergence trial and the four subsequent trials.

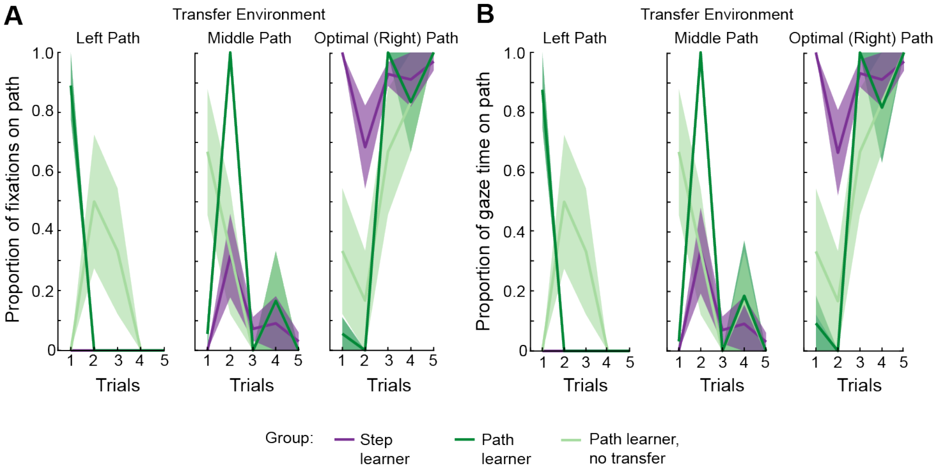


**Figure S5.** Gaze behaviour during the transfer trials for the approach stage. **A**: Proportion of fixations on each path (group mean ± SE). **B**: Proportion of gaze time on each path (group mean ± SE).

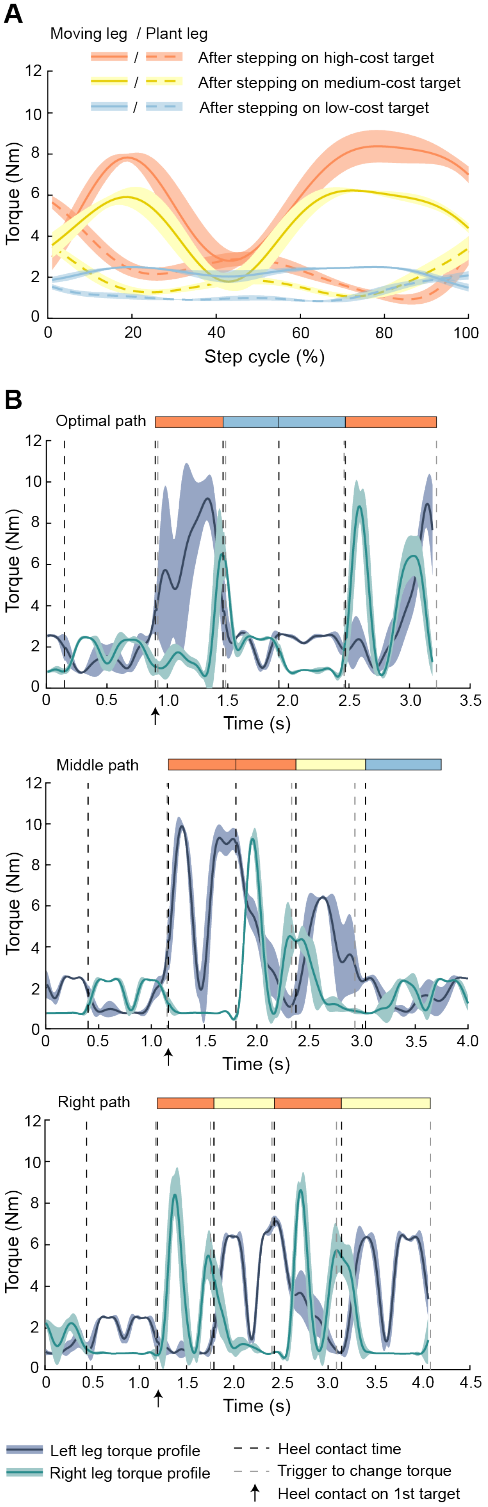


**Figure S6.** Examples of exoskeleton-induced resistive torque profiles from a single participant. **A:** Exoskeleton-induced resistive torque for each coloured step-target using the transfer environment configuration. The participant completed five trials on each path, stepping four times on each colour per trial. For each step-target, torque profiles were separated into swing-leg and support-leg conditions. Prior to averaging, the duration of each individual step was normalized to 100 samples, after which torque profiles were averaged across all occurrences of that step-target and across trials. Shaded regions represent $\pm 1$ SD. Participants consistently initiated walking with the same lead leg according to the selected path. **B:** Exoskeleton-induced resistive torque for each coloured step-target using the learning environment configuration. The participant completed five trials on each path. Torque profiles for each specific step-target were averaged across trials following temporal normalization. Specifically, the duration of each step was resampled to the mean duration of that step-target across trials before averaging (e.g., a step with an average duration of 0.7 s was resampled to 70 samples at 100 Hz). Participants consistently initiated walking with the same lead leg according to the selected path. Shaded regions represent $\pm 1$ SD. Step-targets for each of the three paths are illustrated above each plot.
